# Firing Rate Homeostasis Supports Spike-based Learning Through Irregular Spiking

**DOI:** 10.64898/2026.11.28.769925

**Authors:** Huihong Li, Daniel Levenstein

## Abstract

Neuronal activity in the mammalian forebrain is characterized by irregular spiking at low baseline rates, which are maintained by “homeostatic” plasticity of synapses and excitability. This homeostatic plasticity is similar to regularization in machine learning, where auxiliary losses that minimize neural networks’ activity improve their performance and generalization abilities. Whether homeostatic plasticity serves a similar function in networks of neurons that communicate with spikes, rather than scalar rates, remains unknown. To investigate the interplay between homeostatic plasticity, spiking statistics, and learning, we trained spiking neural networks to perform reinforcement learning tasks. We found that networks were most effective with “loose” target rate homeostasis, in which a weak homeostatic loss brought neurons toward a non-zero firing rate. As a result, firing rates were broadly distributed around the target, with fewer silent or high firing rate neurons than their activity-minimizing or unregularized counterparts, and neurons developed super-Poisson irregular spiking that alternated between high rate regular spiking and a “ground state” mode of irregular low rate activity. These brain-like properties maintained neurons’ eligibility for spike-based learning signals against a tendency for task learning to drive neurons toward excessively high-rate spiking or inactivity. Finally, we found that inhibitory synaptic plasticity was sufficient to match the performance of gradient-based regularization in networks constrained by Dale’s law, producing task-trained networks that computed with loosely-balanced excitation and inhibition. These results suggest a close relationship between firing rate homeostasis, irregular spiking, and spike-based learning.

## Introduction

Spiking in the mammalian forebrain is highly irregular (1, 2), and dominated by a low-rate “ground state” in which neurons fire isolated spikes at variable intervals (3). Firing rates in this regime are broadly distributed across neurons (4, 5), and maintained by multiple feedback mechanisms that modify synaptic strengths and neuronal excitability to raise or lower a neuron’s firing rate in response to perturbation (6–8). Computational models suggest that this “homeostatic” plasticity stabilizes circuits against runaway Hebbian plasticity (9, 10), limits the metabolic cost of action potentials (11, 12), and preserves a state of balanced excitation and inhibition that keeps neurons close to threshold so fluctuations in their input can drive spiking (13–16). However, these models have mostly used random networks, or networks that learn through unsupervised rules such as spike-timing-dependent plasticity (STDP), and how homeostasis shapes dynamics and computation in networks that solve complex tasks remains unknown.

In machine learning, regularization techniques that use auxiliary losses to regulate neurons’ activity shape learned representations and can improve networks’ performance and generalization ability (17). In recurrent networks trained on neuroscience tasks, such losses also promote more brain-like dynamics (18–21). However, unlike regularization that simply reduces activity, biological homeostasis returns neurons to non-zero firing rate set points (22, 23), and unlike the rate-based neurons used in machine learning, neurons in the brain use discrete spikes to communicate. Previous work has shown that activity penalties stabilize spiking network training and keep firing sparse (24–26), but these penalties only bound or minimize activity and do not reproduce brain-like irregular spiking. Thus, it remains unknown if homeostatic plasticity, and the irregular dynamics it produces, simply stabilize activity and limit energy expenditure, or if they support learning.

Task-trained spiking neural networks (SNNs) provide an ideal framework to investigate this question. Surrogate gradient methods and biologically plausible local learning rules, such as eligibility propagation (e-prop), now make it possible to train SNNs on complex tasks, including reinforcement learning tasks where agents must navigate virtual environments to acquire rewards (27–31). Task-trained rate networks reproduce many features of neural activity recorded in animals performing the same tasks (32–35), but task-trained SNNs are generally not required to be “brain-like”, as many of them reach competitive performance only at high rates that approximate the continuous activations of rate networks (36).

Here, we ask how firing-rate homeostasis shapes the dynamics of spiking networks, and whether these changes support learning. We trained recurrent SNNs with eligibility propagation on reinforcement learning tasks, including standard benchmarks and gridworld foraging tasks. We found that loose homeostatic plasticity to a non-zero target rate improved learning. This was because target rate homeostasis counteracted a tendency of task learning to silence or saturate neurons and to reduce spiking between neurons’ high-rate “activated states” when they were engaged in task-relevant computations, which both restricted learning with spike-based eligibility signals. As a result, networks with loose target rate homeostasis had neurons with mean firing rates that were broadly distributed around the target, and developed super-Poisson irregular spiking that alternated between high-rate regular spiking and a low-rate “ground state” of isolated spikes. Finally, we found that inhibitory STDP was sufficient to capture these dynamics, and matched gradient-based regularization performance in networks constrained by Dale’s law with loosely-balanced excitation and inhibition. These findings suggest that firing-rate homeostasis produces irregular spiking that maintains an optimal regime for spike-based learning.

## Results

To investigate how homeostasis shapes learning, computation, and spiking statistics, we trained recurrent networks of adaptive leaky integrate-and-fire neurons to solve reinforcement learning tasks (Fig. 1A). Synaptic weights in the network were updated using adaptive eligibility propagation (29), an algorithm in which synaptic eligibility traces that track each neuron’s recent spike history are combined with learning signals to maximize the reward obtained from the environment (Fig. 1B). Weight updates were accumulated and applied online every 100 environment steps (Methods), following

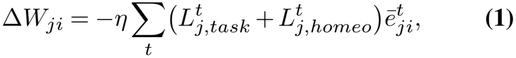

where *η* is the learning rate, 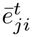 is the eligibility trace of the synapse from neuron *i* to neuron *j*, 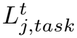 is the task learning signal that combines a global TD error term with neuron-specific policy and value errors projected back onto neuron *j* through feedback weights, and 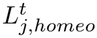 is the homeostatic learning signal for neuron *j*. A similar rule was used to update cellular biases (Methods).

**Fig. 1.**
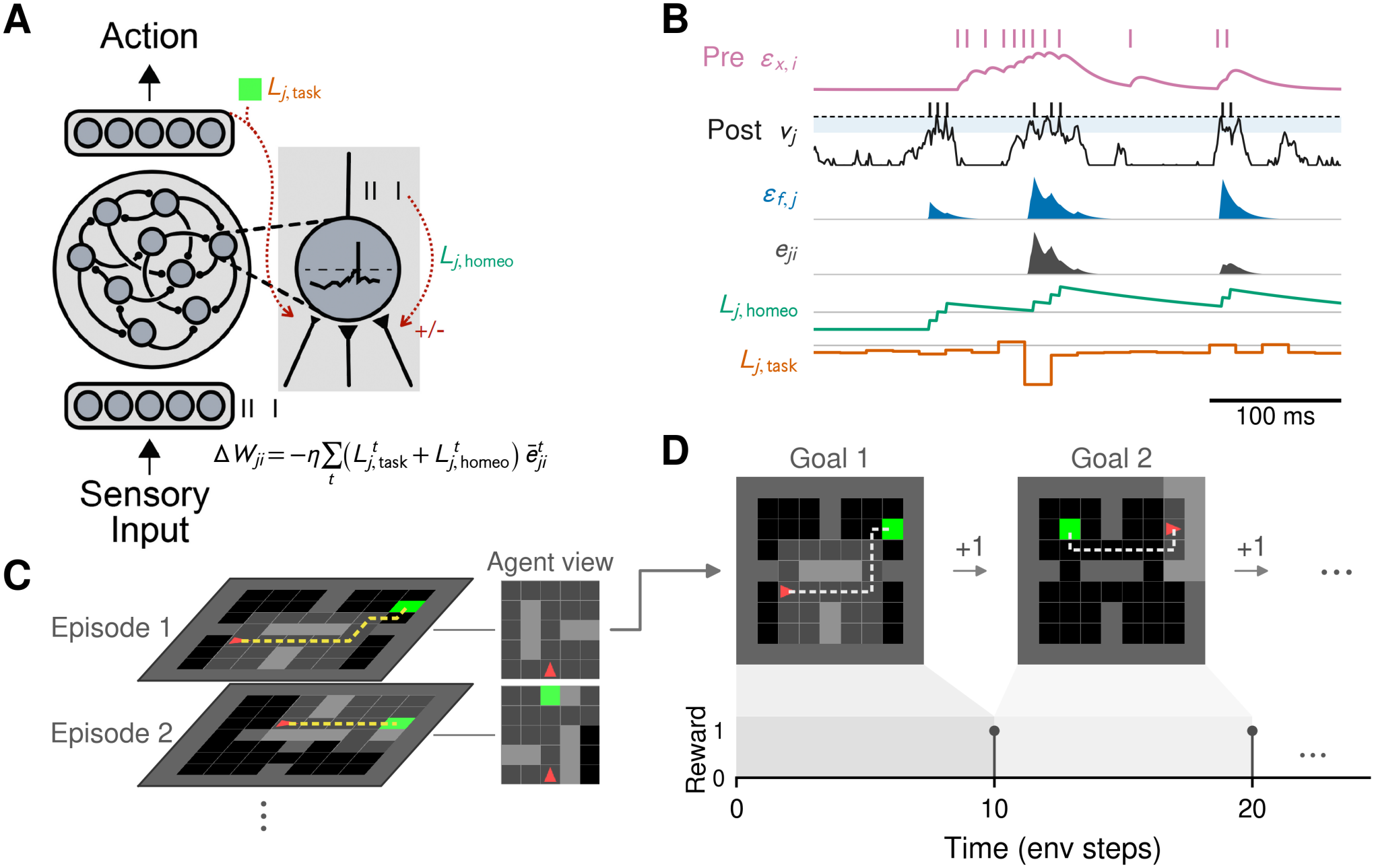
Spiking actor–critic networks trained with e-prop and firing-rate homeostasis. **(A)** Model. Sensory input drives a recurrent network of adaptive leaky integrate-and-fire neurons, whose spikes are read out by an action head. Each weight change sums a task learning signal *L*_*j*,task_ and a homeostatic learning signal *L*_*j*,homeo_, each gated by the eligibility trace *ē*_*ji*_ of the synapse (eligibility propagation, e-prop). The task signal is driven by reward (green square), and the homeostatic signal by the neuron’s own firing rate. **(B)** The e-prop update at one synapse of a trained FourRooms network. From top, presynaptic spikes and their trace *ϵ*_*x,i*_, the postsynaptic voltage *v*_*j*_ with its spikes (dashed line, threshold; shading, the window where the surrogate derivative is non-zero), the postsynaptic trace *ϵ*_*f,j*_, the eligibility trace *e*_*ji*_ = *ϵ*_*f,j*_ *ϵ*_*x,i*_, and the homeostatic and task learning signals. **(C)** FourRooms task. Each episode draws a new layout, and the agent sees a 5 × 5 egocentric view (right). **(D)** Within an episode, reaching the goal gives a reward of +1 with step costs *r* = −0.01 and the goal reappears at a new position. Shown are the first two goals of episode 1 in C, with the reward against time in environment steps.

Tasks included reinforcement learning benchmarks and foraging tasks in which an agent used egocentric sensory inputs to navigate a gridworld environment and maximize the number of rewards collected in each trial (Fig. 1C,D, Table 1). In each task, sensory information from the environment was encoded in a spiking encoding layer, while an output layer integrated the network’s activity to select actions and estimate state values at each environmental time step (Methods).

**Table 1.** Reinforcement-learning tasks: observations, actions, rewards and episode step limits.

| Task | Sensory input | Actions | Reward | Step limit |
|---|---|---|---|---|
| CartPole | (*x*, *ẋ*, *θ*, *θ̇*), 4-D | left, right | +1 per step | 500 |
| Acrobot | (cos *θ*<sub>1,2</sub>, sin *θ*<sub>1,2</sub>, *θ̇*<sub>1,2</sub>), 6-D | left, none, right | −1 per step | 500 |
| Pong | ball (*x*, *y*), paddles *y*, 4-D | stay, up, down | ±1 per point | 200 |
| Empty | egocentric RGB, 3 × 5 × 5 | left, right, forward | +1 goal, −0.01 step | 100 |
| FourRooms | egocentric RGB, 3 × 5 × 5 | left, right, forward | +1 goal, −0.01 step | 100 |
| FloorContext | egocentric RGB, 3 × 5 × 5 | left, right, forward | ±1 target, −0.01 step | 100 |

**Table 2.** Model and training default hyperparameters.

| Symbol | Description | Value | Symbol | Description | Value |
|---|---|---|---|---|---|
| *Network and neuron* |  |  | *Learning* |  |  |
| *N* | number of recurrent neurons | 500 | *γ*<sub>surr</sub> | surrogate-gradient amplitude | 0.3 |
| *K* | micro-steps per environment step | 20 | *η* | learning rate | 10<sup>−3</sup> |
| *τ<sub>m</sub>* | membrane time constant | 20 ms | *λ* | weight decay | 10<sup>−3</sup> |
| *τ*<sub>syn</sub> | synaptic time constant | 5 ms | *γ* | discount factor | 0.99 |
| *τ<sub>a</sub>* | adaptation time constant | 200 ms | *c<sub>V</sub>* | value coefficient | 1 |
| *β* | adaptation strength | 3.5 | *c<sub>H</sub>* | entropy coefficient | 2 × 10<sup>−3</sup> |
| *v*<sub>th</sub> | baseline threshold | 1 |  | update interval | 100 env. steps |
| *t*<sub>ref</sub> | refractory period | 5 ms |  | gradient clip | 3× |
| *σ*<sub>noise</sub> | stationary membrane noise SD | 0.97 | *Homeostasis* |  |  |
| *τ*<sub>out</sub> | readout time constant | 10 ms | *f*<sub>target</sub> | target firing rate | 10 Hz |
|  | initial spectral radius of *W*<sup>rec</sup> | 0.9 | *τ*<sub>fr</sub> | homeostatic time constant | 200 ms |
|  |  |  | *c*<sub>fr</sub> | homeostatic gain | 1 |
|  |  |  | *N*<sub>pre</sub> | pre-homeostasis updates | 200 |
|  |  |  | *Dale’s law and biological rules* |  |  |
|  |  |  | *f<sub>E</sub>* | excitatory fraction | 0.8 |
|  |  |  |  | gamma shape of *W̃* at init | 2 |
|  |  |  |  | iSTDP trace time constant | 20 ms |

We modeled firing rate homeostasis in each neuron *j* as

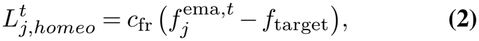

where *c*_fr_ sets the strength of homeostasis relative to task learning, 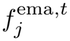 is an exponential moving average of its firing rate, and 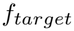 is the firing rate target (Methods). Homeostatic learning was therefore local to each neuron and dynamic, depending on each its recent activity.

### Target-Rate Homeostasis Enhances Learning and Performance in Trained Spiking Networks

We found that firing rate homeostasis dramatically improved learning and task performance. In all tasks, networks with firing rate homeostasis learned faster and more reliably (Fig 2A-B), and often achieved better performance than unregularized networks (*c*_fr_ = 0). Interestingly, networks in which the homeostatic loss brought neurons toward a non-zero target rate performed better than rate-minimizing networks (*f*_target_ = 0). The advantage of this “target rate” homeostasis was more prominent in more difficult tasks. For example, as we enlarged the size of the FourRooms environment target-rate networks reached a goal in 36% of episodes on the largest map and rate-minimizing networks performing close to a random policy (9% vs 8%, Fig 2C), while unregularized networks almost never reached a goal on maps of size 11 or larger. This improvement peaked at an intermediate target firing rate (Fig 2D), generally around 10Hz for all tasks and consistent across changes in model architecture, learning algorithm, initialization, and other biophysical and computational hyperparameters.

**Fig. 2.**
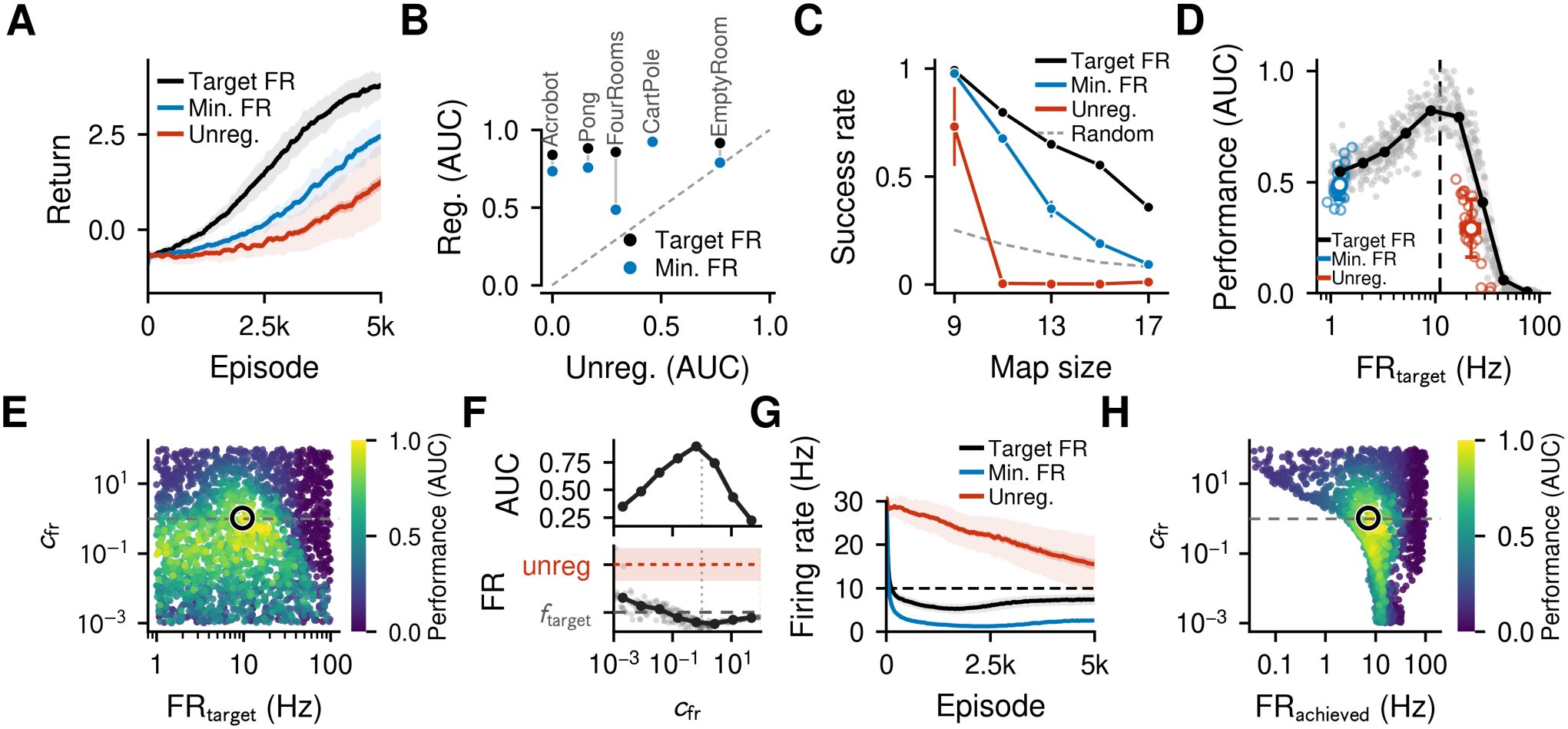
Target firing-rate homeostasis supports learning. **(A)** Return in FourRooms for networks with target firing-rate homeostasis (Target FR, black), firing-rate minimization (Min. FR, blue) and no regularization (Unreg., red). Mean ± SEM. **(B)** Performance, quantified by the area under the learning curve (AUC, normalized by the best-performing network), of the regularized networks against the unregularized networks in each of five tasks, for Target FR (black) and Min. FR (blue). Mean ± SEM. The dashed line marks identity. **(C)** Success rate (fraction of episodes in which at least one goal is reached, last 1000 of 10 000 episodes) as a function of FourRooms map size, for the three groups in A. Mean ± SEM over 5 networks. The dashed line marks a random policy. **(D)** Performance (AUC) as a function of target firing rate in FourRooms at *c*_fr_ = 1. Gray dots are single networks and the black line their binned mean. Blue and red open circles are the Min. FR and unregularized networks, plotted at their achieved rate (filled marker, group mean ± SD). The dashed line marks the best target rate. **(E)** Performance (AUC) across target firing rate and homeostatic strength *c*_fr_ in FourRooms (the homeostasis plane, 2000 networks). Each dot is one network. The ring marks the Target FR example network, and the dashed line marks *c*_fr_ = 1. **(F)** Performance (AUC, top) and normalized firing rate (bottom) as a function of *c*_fr_ in FourRooms at a target rate of ~10 Hz. In the bottom panel, the firing rate runs from the mean rate of the unregularized FourRooms networks (unreg, 22 Hz) to the target rate *f*_target_, and the red band marks the unregularized rate’s mean ± SD (22.3(42) Hz, 30 networks). The dotted line marks *c*_fr_ = 1. **(G)** Firing rate over training in FourRooms for the three groups in A. The dashed line marks *f*_target_ = 10 Hz. Mean ± SEM. **(H)** Homeostatic strength *c*_fr_ against achieved firing rate over the networks in E, colored by performance (AUC). The ring marks the Target FR example network, and the dashed line marks *c*_fr_ = 1.

In addition, we found that the improvement from firing rate homeostasis only occurred at intermediate strengths, when it weakly influenced firing rates (*c*_fr_ ≈ 1, Fig. 2E,F). In this “loose” homeostatic regime, networks’ mean firing rates did not reach *f*_*target*_, but shifted toward a task-specific achieved firing rate (Fig. 2G), that was also achieved by well-performing target-rate networks with different *c*_fr_ and *f*_*target*_ (Fig. 2H).

Beyond its effects on mean firing rates, loose target-rate homeostasis had a dramatic effect on networks’ firing rate distributions. After training, both unregularized (*c*_fr_ = 0) and activity-minimizing (*f*_target_ = 0) networks developed a large fraction of silent neurons that never fired during a trial (Fig. 3A,B). In these networks, the decrease in mean firing rate over training reflected a loss of active neurons (Fig. 3C). In contrast, networks with target-rate homeostasis developed few silent neurons, and a firing rate distribution of active neurons which was distributed around the firing rate target. This was because the homeostatic loss counteracted a tendency of task-related plasticity to widen the firing rate distribution – pushing some neurons toward higher and higher rates and others towards inactivity (Fig. 3D). As a result, the CV of firing rates increased over training in the activity-minimizing and unregularized networks, while it remained stable in target-rate homeostasis networks (Fig. 3E).

**Fig. 3.**
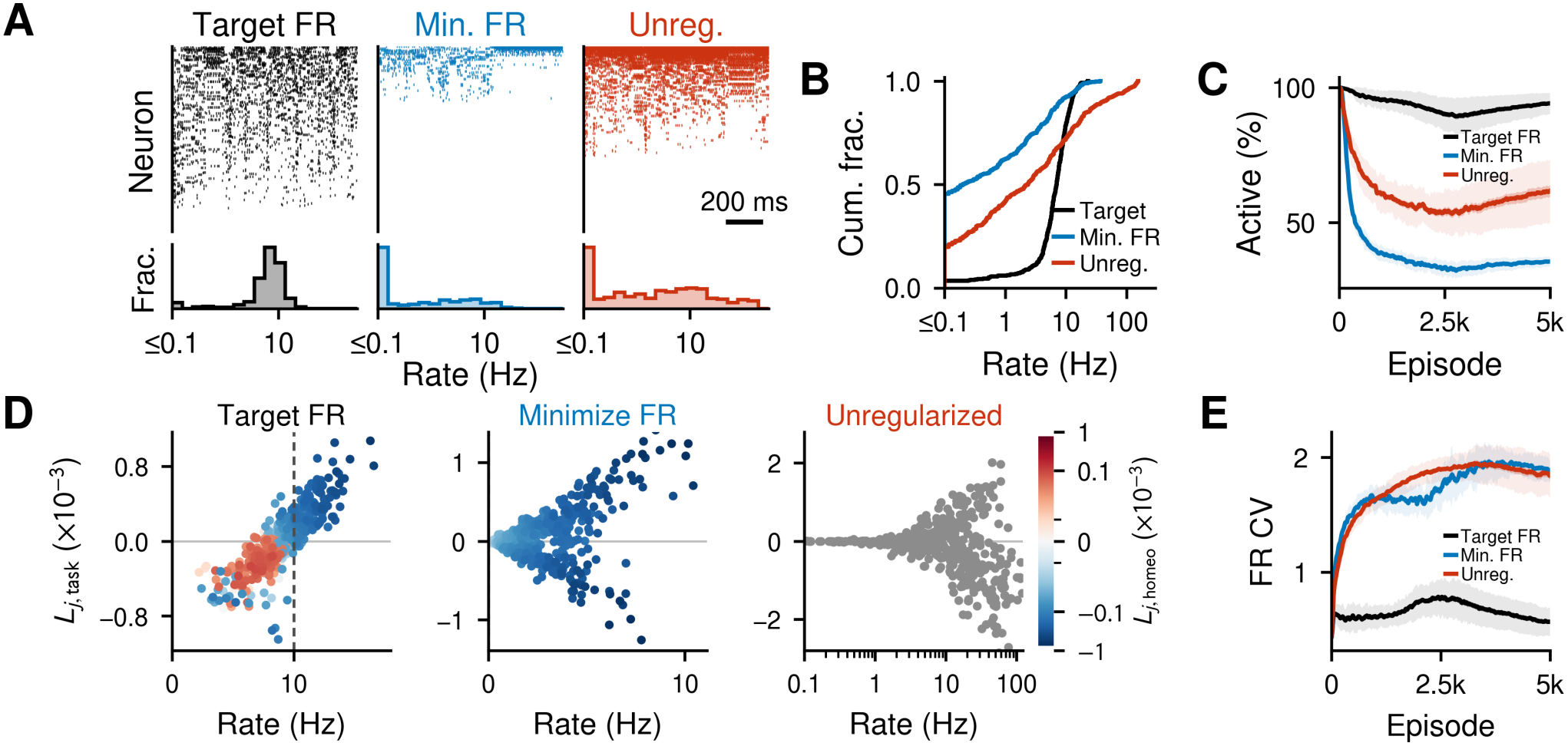
Loose target-rate homeostasis keeps neurons active by counteracting the task-driven spread of firing rates. **(A)** Spike rasters (top, 1000 ms of one greedy episode, neurons sorted by firing rate) and per-neuron firing-rate distributions over 30 greedy episodes (bottom) of the Target FR, Min. FR and unregularized example networks in FourRooms. Neurons below 0.1 Hz are pooled in the first bin. **(B)** Cumulative distribution of per-neuron firing rates of the three networks in A. **(C)** Percentage of active neurons over training in FourRooms. Mean ± SEM, colors as in A. **(D)** Time-averaged task learning signal *L*_*j*,task_ of each neuron against its firing rate, for the three networks in FourRooms. Color shows the neuron’s homeostatic learning signal *L*_*j*,homeo_ (red raises the rate, blue lowers it). The unregularized network has no homeostatic signal (gray). The dashed line marks the network’s *f*_target_. **(E)** Across-neuron CV of the firing rate over training in FourRooms. Mean ± SEM, colors as in A.

### Target Firing Rate Homeostasis Promotes Irregular Spiking

In addition to mean firing rates, we found that homeostasis had a significant effect on the statistics of individual spike trains (Fig. 4A). We quantified this spiking variability by measuring the coefficient of variation (CV) of cells’ inter-spike interval (ISI) distributions and the ISI CV_2_ (a temporally local measure of local irregularity (37)(Methods). Among target rate networks, spiking was most irregular in those that achieved the firing rate that gave the best performance (Fig. 4B). These networks had roughly locally-Poisson spiking, with CV2 ≈ 1, and globally supra-Poisson spiking, CV>1, (Fig. 4B). To quantify the relationship between performance and these spiking properties, we computed their Spearman correlation with performance and the cross-validated *R*^2^ of a quadratic fit. Across networks with different values of *c*_fr_ and *f*_*target*_, performance was closely related to spiking irregularity, such that the best performing networks were those with both high CV and CV2 of active units (Fig. 4C). Combining CV and CV2s was able to explain 75% of the variance of networks performance, and adding the proportion of active units raised this to 80% (Fig. 4D). A similar pattern was seen across tasks, where both high CV and CV2 correlated with performance at *ρ* = 0.48–0.86 and the three measures together explained 73–91% of the variance (Fig. 4E). In short, irregular spiking was closely related to networks’ performance.

**Fig. 4.**
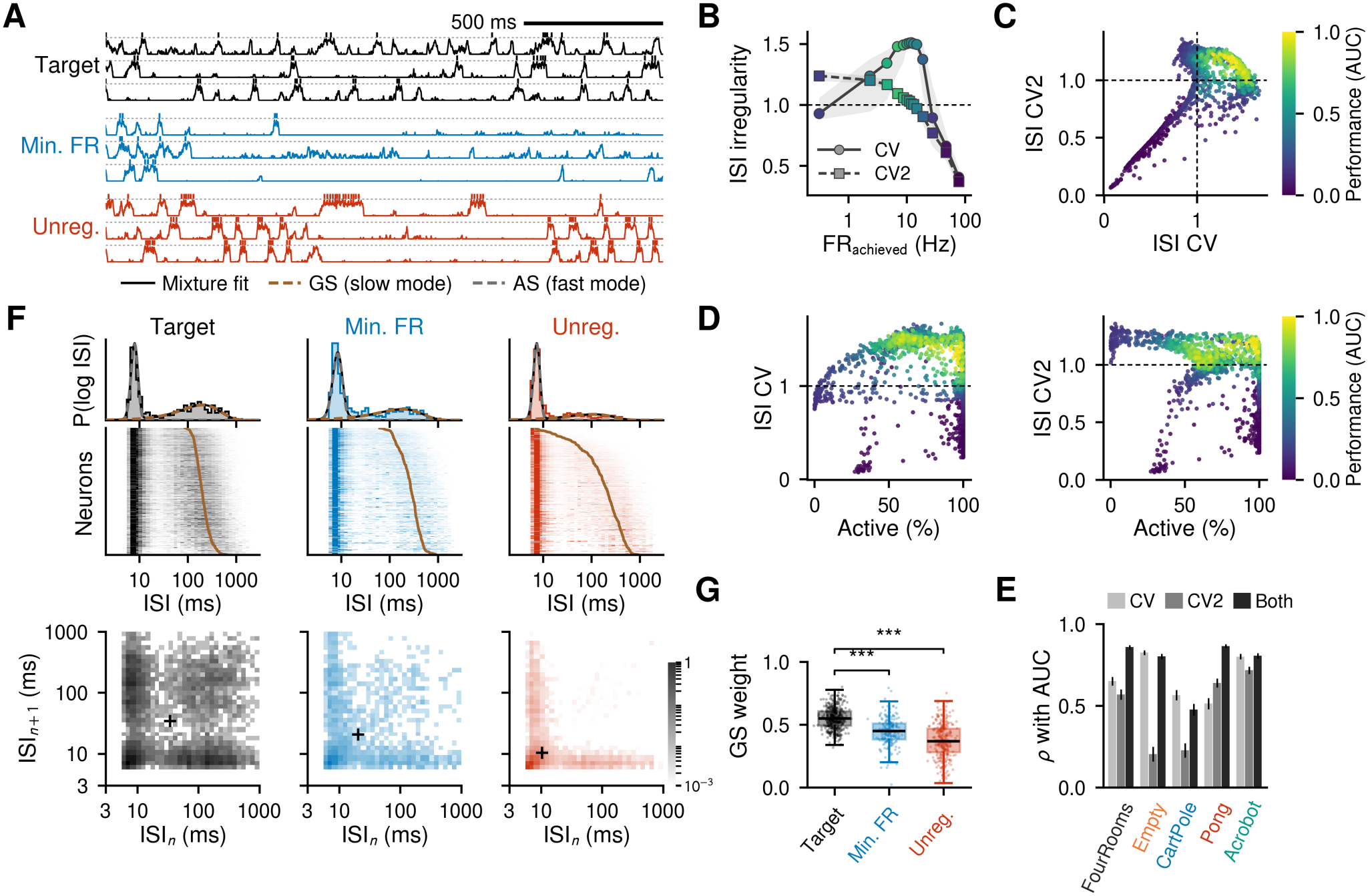
Target-rate homeostasis promotes irregular, ground-state spiking, and irregularity correlates with performance. **(A)** Membrane voltage and spikes of three representative neurons from each of the Target FR, Min. FR and unregularized example networks in FourRooms. Dotted lines mark threshold. **(B)** ISI CV (circles, solid) and ISI CV2 (squares, dashed) as a function of achieved firing rate over the homeostasis plane in FourRooms (the networks in Fig. 2D). Markers show the median in equal-count firing-rate bins, colored by the bin’s mean performance (AUC), and the gray band the IQR. The dashed line marks 1. **(C)** ISI CV against ISI CV2 over the homeostasis-plane networks in FourRooms, colored by performance (AUC). Dashed lines mark ISI CV = 1 and ISI CV2 = 1. **(D)** ISI CV (left) and ISI CV2 (right) against the percentage of active neurons over the homeostasis plane in FourRooms, colored by performance (AUC). Dashed lines mark 1. **(E)** Spearman correlation with performance (AUC) of ISI CV, ISI CV2 and both (the smaller of their two percentile ranks), over the homeostasis plane in each of five tasks. Error bars show the 95% CI. **(F)** Top, log-ISI distribution of the neuron with the median GS weight in each network of A, with a two-component log-gamma mixture fit (black) split into a slow ground-state mode (GS, brown) and a fast activated-state mode (AS, gray). Middle, log-ISI distribution of every active neuron (at least 30 ISIs over 30 episodes), normalized per neuron and sorted by GS rate. The brown line marks each neuron’s mean GS ISI. Bottom, ISI return maps (ISI_*n*+1_ against ISI_*n*_, every neuron) of each network over one greedy episode, as a log-binned density normalized to its maximum (log color scale, 10^−3^ to 1). The cross marks the geometric-mean ISI. **(G)** GS weight (fraction of ISIs in the slow mode) of every fitted neuron in the three networks. Boxes show the median and IQR, whiskers 1.5 IQR. ^***^ *p <* 0.001, Mann–Whitney U test.

To understand what spiking pattern underlies high CV and CV2 in the best performing networks, we examined the ISI distributions of individual cells (Methods). Each cell’s ISI distribution showed two distinct modes and was well fitted by a mixture of gamma distributions (Fig. 4F). Across cells, these fits revealed a high-rate mode of more regular intervals that was seen in all neurons (AS mode), and a low-rate mode of irregular intervals at neuron-specific rates (GS mode, Fig. 4F), as previously observed in multiple forebrain regions (3). A neuron’s mean firing rate was set mostly by its GS rate (*R*^2^ = 0.71–0.92 of the across-neuron variance in log rate), little by the fraction of ISIs in AS mode (*R*^2^ = 0.19–0.54) and not at all by its AS rate (*R*^2^ ≤ 0.08). While activity-minimizing, unregularized, and target-rate homeostasis networks all showed this structure, target-rate homeostasis networks had significantly more intervals in the low-rate mode (Fig. 4G), and these intervals corresponded to isolated spikes between periods of high-rate spiking, rather than the silent periods between bursts in activity-minimizing and unregularized networks, as indicated by the on-diagonal density in the ISI return map, (Fig. 4F).

### Sustained homeostasis during the task supports learning and continual learning

We next investigated if the beneficial effects of homeostatic plasticity could be attributed to its impact on learning or on its ability to support computation at inference. We introduced a homeostatic pretraining phase (pre-homeostasis), in which the network was driven by rate-matched Poisson input and trained with the target rate loss prior to task learning (Fig. 5A, shaded). We found that pre-homeostasis marginally improved the speed of learning (Fig. 5B). Surprisingly, pre-homeostasis networks which were then trained with task learning only (i.e. without the homeostatic loss during training) performed nearly as well as those co-trained with homeostasis (Fig. 5C), and their mean rate stayed close to *f*_target_ during the task (Fig. 5A), in all but one task (acrobot). Despite this small effect on task performance and mean firing rate, trained networks showed signatures of non-homeostatic training: firing rate CV and the fraction of inactive neurons was significantly higher than networks with homeostatic plasticity throughout learning (Fig. 5D,E). This suggested that the network activity facilitated by target rate homeostasis has a bigger effect on the network’s ability to learn, in comparison to its effect on performance in trained networks, but requires sustained homeostasis to be maintained during training.

**Fig. 5.**
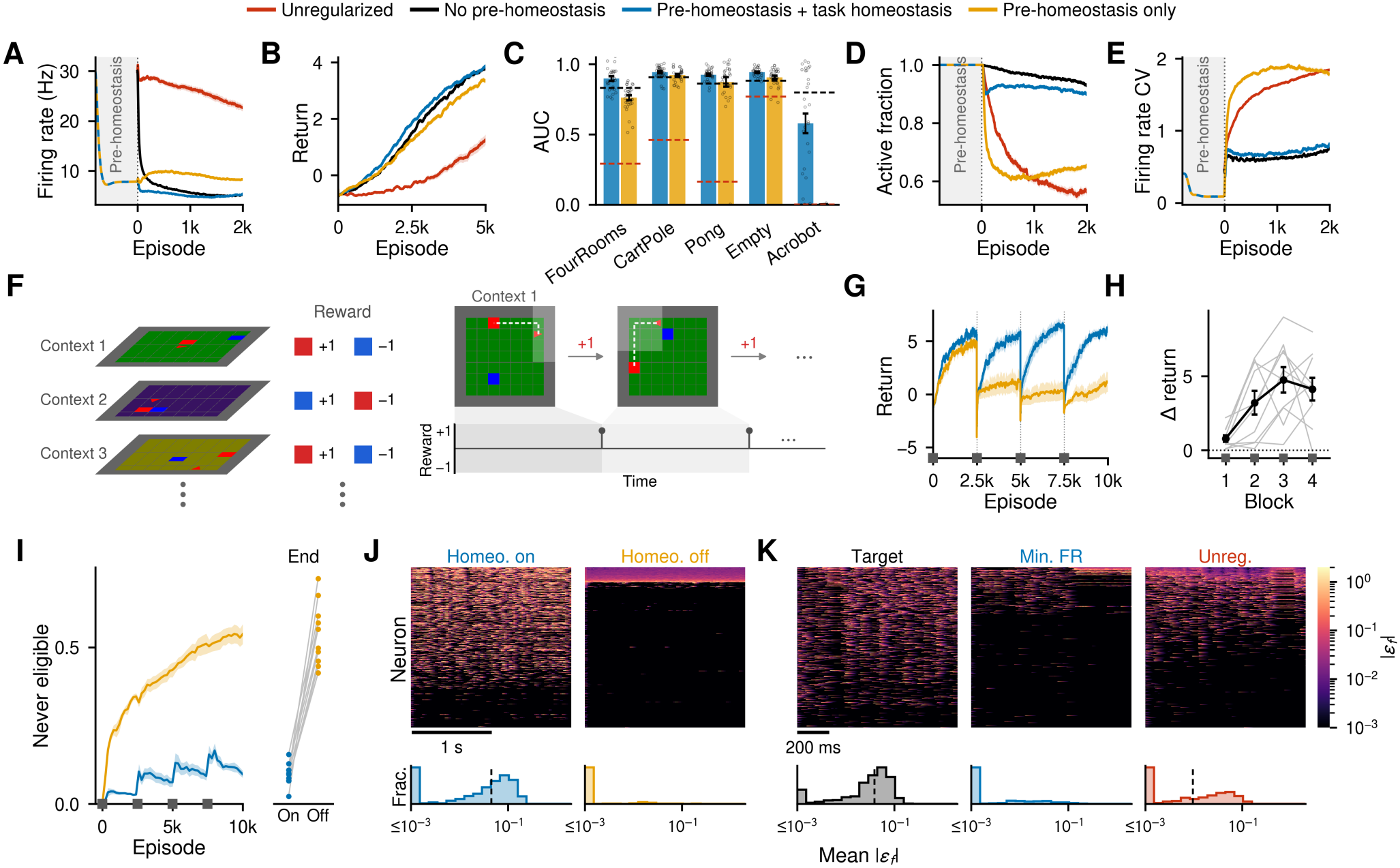
Homeostasis during the task supports learning and continual learning. **(A)** Firing rate in FourRooms through homeostatic pre-training (pre-homeostasis, shaded) and the first 2000 task episodes. Pre-homeostasis applies firing-rate homeostasis alone on Poisson input, with no task (both pre-homeostasis conditions share this phase, drawn as dashed lines). Afterwards homeostasis stays on (pre-homeostasis + task homeostasis, blue) or is switched off (pre-homeostasis only, yellow). Black, homeostasis during the task without pre-homeostasis. Red, unregularized. Mean ± SEM. **(B)** Return in FourRooms for the conditions in A. Mean ± SEM. **(C)** Performance (AUC) across five tasks for the two pre-homeostasis conditions. Bars show the mean ± SEM and dots single networks. Black and red dashed lines mark the no-pre-homeostasis and unregularized means. **(D)** Fraction of active neurons in FourRooms for the conditions in A. **(E)** Across-neuron CV of the firing rate over trainin in FourRooms for the conditions in A. The dashed line marks 1. **(F)** Continual foraging task. Left, the first three of contexts. Each context sets the floor color and which of two targets gives *r* = +1 (red or blue), while the other target gives *r* = −1. Contexts follow each other in blocks of 2500 episodes, in a random order for each seed. Right, two steps of an example episode in context 1. Touching either target respawns both, with the reward against time below. **(G)** Return over the first four blocks for pre-homeostasis + task homeostasis (blue) and pre-homeostasis only (yellow). Dotted lines and squares mark context switches. Mean ± SEM over 10 seeds. **(H)** Difference in mean block return between the two conditions in G (homeostasis on minus off), paired by seed. Gray lines are single seeds and black the mean ± SEM. **(I)** Fraction of neurons whose postsynaptic eligibility |*ϵ*_*f*_| never exceeds 10^−2^*γ* in one probe episode of the current context, every 200 episodes. Mean ± SEM. Right, the checkpoint at 10 000 episodes, with lines pairing seeds. **(J)** |*ϵ*_*f*_| of all neurons over one probe episode at 10 000 episodes of one seed, with homeostasis on (left) and off (right). Neurons are sorted by firing rate. Bottom, distribution of per-neuron mean |*ϵ*_*f*_|. The dashed line marks the median. **(K)** As J for the Target FR, Min. FR and unregularized example networks in FourRooms.

We thus hypothesized that the ability of these networks to continue learning amid changes to the task environment would be impaired. To test this, we built a continual foraging task in which different contexts followed each other in blocks of 2500 episodes (Fig. 5F). Each context was signaled by the floor color and rewarded one of two targets while punishing the other, so the rewarded target changed between contexts. We found that continued homeostasis was necessary for networks’ ability to learn after context switches (Fig. 5G). Return fell at context switches in both conditions, but networks that only included the homeostatic loss during pre-training were unable recover performance, while networks with continued homeostasis during training were able to adapt to the new context and reached higher returns in each subsequent block (Fig. 5H).

To understand why homeostasis is needed during the task, we examined the postsynaptic eligibility traces at the end of training. With homeostasis, eligibility was spread across most neurons throughout the episode, and preserved during periods between high-rate spiking (Fig. 5I). Without it, a small group of high-rate neurons carried large eligibility while most neurons had almost none (Fig. 5J, right). Similar results were seen when comparing target-rate homeostasis, activity-minimizing, and unregularized networks in the FourRooms task (Fig. 5K).

### Inhibitory plasticity is sufficient to match

#### gradient-based regularization

Several local homeostatic mechanisms have been proposed to stabilize neuronal firing rates, including synaptic scaling (9), inhibitory spike-timing-dependent plasticity (iSTDP, (7)), and intrinsic plasticity (IP, (38)). We next asked whether these brain-inspired mechanisms could replace the gradient-based homeostatic regularization in a more biologically realistic circuit (Fig. 6A). We trained networks that obeyed Dale’s law (Fig. 6B,C) and replaced the gradient-based homeostatic term with local plasticity rules (Methods). Dale networks with all three rules or with gradient-based regularization kept the two-mode ISI distributions of networks without Dale’s law (Fig. 6E), and placed slightly more intervals in the ground state (Fig. 6E). Networks with all biological homeostasis also had fewer silent neurons than gradient-regularized ones (0.9% with all three rules vs. 9.5%). We found that, while all of these networks outperformed networks trained on the task alone (Fig. 6F), networks with iSTDP, alone or combined with the other rules, reached or exceeded the performance of Dale networks with gradient-based regularization (Fig. 6D,F). Networks with iSTDP also spiked more irregularly than networks with synaptic scaling or IP alone (Fig. 6F).

**Fig. 6.**
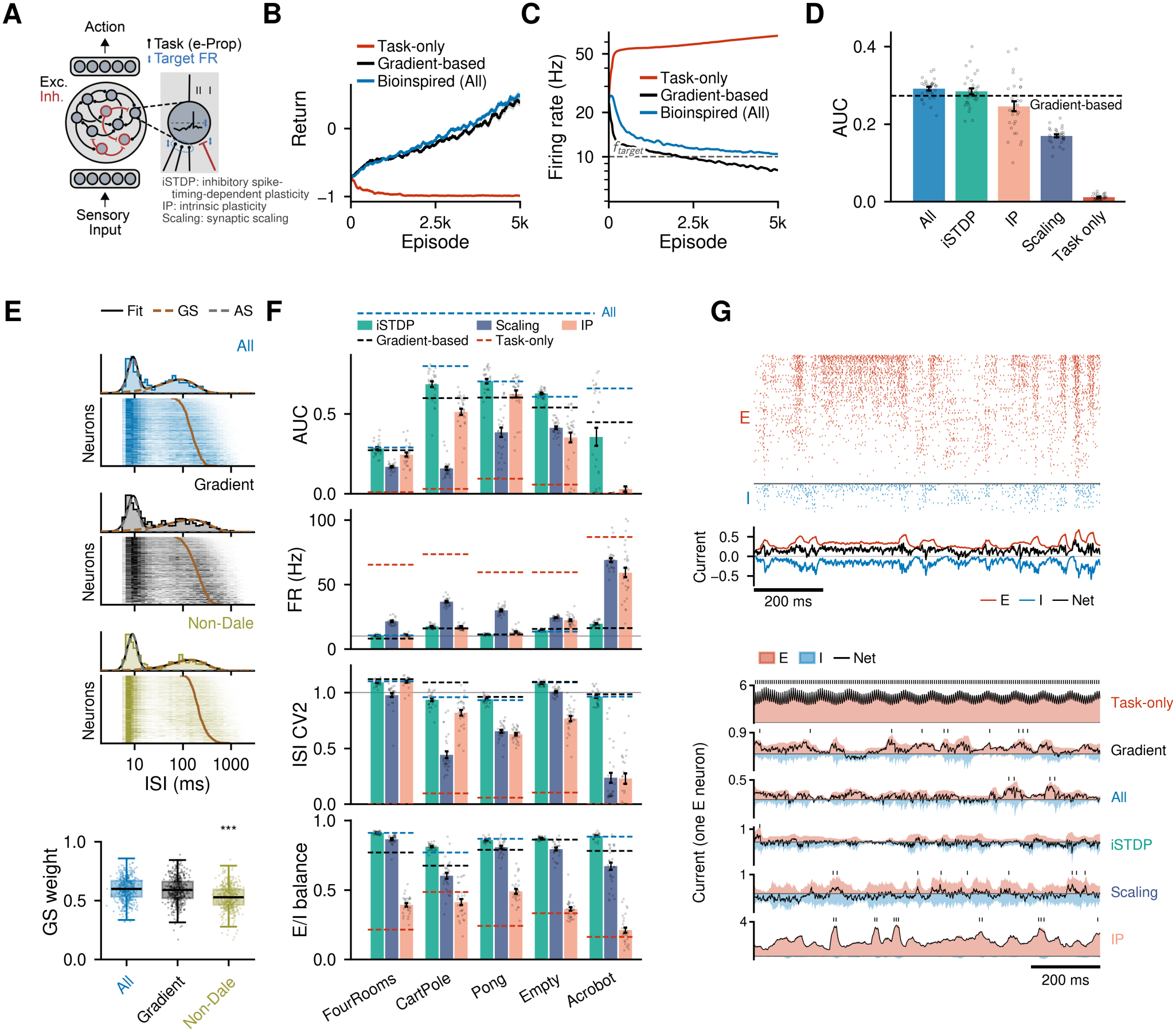
Local homeostatic plasticity matches gradient-based firing-rate regularization in Dale networks. **(A)** Network obeying Dale’s law, with separate excitatory and inhibitory populations. Recurrent weights are trained by the task (e-prop) and held near the target firing rate by local homeostatic rules, which are inhibitory spike-timing-dependent plasticity (iSTDP), intrinsic plasticity (IP) and synaptic scaling. **(B)** Return in FourRooms for Dale networks trained on the task alone (Task-only, red), with gradient-based firing-rate regularization (Gradient-based, black), or with all three local rules together (blue, labeled Bioinspired (All) in the legend and All in D–G). Mean ± SEM. **(C)** Firing rate over training for the networks in B. The dashed line marks *f*_target_. **(D)** Performance (AUC) in FourRooms for all three rules together (All), each local rule alone, and Task-only networks. Bars show the mean ± SEM and dots single networks. The dashed line marks the Gradient-based mean. **(E)** ISI distributions of the FourRooms network with all three rules (All), with Gradient-based regularization (Gradient) and without Dale’s law with gradient-based regularization at 10 Hz (Non-Dale). Top, log-ISI distribution of the neuron with the median GS weight, with a two-component log-gamma mixture fit (black) split into a slow ground-state mode (GS, brown) and a fast activated-state mode (AS, gray). Bottom, log-ISI distribution of every fitted neuron (at least 30 ISIs over 30 episodes), normalized per neuron and sorted by GS rate. The brown line marks each neuron’s mean GS ISI. Bottom, GS weight (fraction of ISIs in the slow mode) of every fitted neuron in the three networks. Boxes show the median and IQR, whiskers 1.5 IQR. ^***^ *p <* 0.001 against Gradient, Mann–Whitney U test. **(F)** Performance (AUC), firing rate, ISI CV2 and E/I balance across five tasks for each local rule alone (bars, mean ± SEM, dots single networks). Dashed lines mark all three rules together (All, blue), Gradient-based (black) and Task-only (red) means. Gray lines mark *f*_target_ = 10 Hz and ISI CV2 = 1. E/I balance is 1 − |*E* + *I*|*/*(*E* + |*I*|). **(G)** Top, spike raster of the excitatory (E, red) and inhibitory (I, blue) neurons of a Gradient-based network in FourRooms, each sorted by firing rate, with the population E, I and net input current per E neuron below. Bottom, E (red) and I (blue) input current and their sum (black) of one active E neuron (above 1 Hz) in a median-performance network of each condition. Ticks mark spikes.

Irregular spiking in cortex is thought to arise from balanced excitation and inhibition, which can be loose, with excitation and inhibition balancing over longer timescales, or tight, with excitation and inhibition also balancing on fast timescales (39). We therefore asked how each rule shaped the E/I currents onto single neurons (Fig. 6G). None of our networks reached tight balance. Even with iSTDP, the net input remained 19–44% of excitation, and fast E/I fluctuations were only partly correlated (Fig. 6G). Surprisingly, IP left excitation largely unopposed yet still supported learning on FourRooms, CartPole, and Pong (Fig. 6F). E/I balance was therefore not necessary for learning, but it may promote performance, as tighter balance went with higher performance across conditions (Spearman *ρ* = −0.55 to −0.75) (Fig. 6F). Together, these results show that local inhibitory plasticity is sufficient to match the firing rates and learning benefits of gradient-based regularization in Dale networks, while driving the circuit toward an E/I balanced state.

## Discussion

In sum, we found that loose target-rate homeostasis improved learning in recurrent spiking networks trained on reinforcement learning tasks, and that this improvement was attributable to two effects on neuronal spiking statistics. First, it counteracted a tendency of task-driven plasticity to produce silent and high-firing neurons, which disrupted their eligibility for further plasticity. Second, it promoted the expression of a low rate ground state of irregular spiking between task-related activated states, which supported their continued eligibility. In networks constrained by Dale’s law, we found that local inhibitory plasticity was sufficient to match gradient-based regularization, and produced irregularly spiking networks with a loose E/I balance. Together, these results suggest a close relationship between firing-rate homeostasis, irregular spiking, and spike-based learning, whereby firing-rate homeostasis produces distributed irregular spiking that maintains an optimal regime for learning.

Homeostatic plasticity has been extensively studied and is thought to play an important role in maintaining neural networks in a regime characterized by low firing rates and low metabolic costs. The traditional view of homeostasis emphasizes its role in constraining network activity, as action potentials and postsynaptic currents account for substantial portions of cortical energy expenditure (11, 40). Beyond limiting energy expenditure, homeostatic plasticity is also thought to stabilize network activity in response to changes in external input, neuronal excitability, and synaptic strength (6, 41). In vivo experiments have shown that both individual neurons and neuronal populations recover their baseline firing rates following sustained sensory perturbations (22, 23). In doing so, homeostatic plasticity continuously shapes neuronal spiking activity and collective network dynamics. Experimental studies suggest that homeostatic mechanisms regulate cortical networks toward a near-critical regime (42), which has been associated with enhanced dynamic range, information capacity, and information transmission (43–45). These studies suggest that homeostatic plasticity also shapes the computational properties of neural circuits. However, the computational role of homeostatic plasticity and its benefits beyond stabilizing network activity and limiting metabolic costs remain open questions.

The traditional view of homeostatic plasticity as a mechanism for minimizing network activity is similar to activity regularization in machine learning, where auxiliary losses penalize neural activity to improve performance and generalization by constrained neuronal activity or synaptic weights to a functional range (24, 46, 47). However, we found that two properties of homeostatic plasticity, a nonzero target firing rate and loose regulation, are important for improving network performance in reinforcement learning tasks, particularly when continual learning is required. Consistent with previous studies of spiking neural networks and unsupervised learning with Hebbian plasticity, where homeostatic mechanisms are needed to stabilize network activity (48–50), we found that without homeostatic regulation, some neurons tended to fire at high rates while others became silent. A nonzero target firing rate instead constrains network activity within a functional regime, allowing silent neurons to become active again and participate in synaptic weight updates. A similar phenomenon has been observed in deep reinforcement learning, where an increasing fraction of neurons become dormant over training and periodically reinitializing these neurons improves learning and performance (51), or regularization can maintain the diversity of gradients during learning (52). Target-rate homeostasis may serve a similar function in biological networks, preventing the loss of neuronal participation without requiring the reinitialization of synaptic weights. In unsupervised learning, Hebbian weight updates similarly depend on both presynaptic and postsynaptic activity (53). Thus, beyond minimizing network activity, homeostasis with a nonzero target firing rate supports learning by maintaining neuronal participation.

Second, we found that homeostatic regulation should be sufficiently loose to stabilize network activity without interfering with task learning. We found that networks performed best when homeostatic regulation was just strong enough to constrain network activity. Biological observations also suggest that homeostatic regulation need not tightly constrain the firing rate of every neuron. In cultured hippocampal networks, the population mean firing rate recovered following increased inhibition, even though almost 90% of individual neurons settled at different firing rates (54). In adult visual cortex, activity recovery following sensory deprivation was restricted to a subset of excitatory neurons (55). In our model, loose homeostatic regulation allowed heterogeneous firing rates and temporally structured spiking activity to emerge during learning (Figs. 3A and 4F). Tightly constraining neurons toward homogeneous activity may also explain why some forms of activity regularization did not improve performance in previous studies of supervised learning (56). In supervised learning, where the dataset and task objective largely constrain network dynamics, regulating spiking statistics may introduce a competing objective with little computational benefit. Indeed, we found that networks with the same homeostatic strength but a target rate that was heterogeneous across neurons performed comparably to networks with a homogeneous target rate (data not shown). Consistent with our findings, previous work has shown that a period of homeostatic plasticity prior to task learning can recover neuronal activity and facilitate subsequent supervised learning, even when homeostatic plasticity is no longer present during the task (57). However, we found that continued homeostatic plasticity was important for maintaining the network’s ability to learn when the task changed. We propose that loose homeostasis supports learning by maintaining neuronal participation while preserving the flexibility of individual neurons to develop task-dependent activity patterns.

One of the most surprising results of this study is that irregular, super-Poisson spiking with a prominent ground-state mode emerges naturally during task learning under loose target-rate homeostasis. The highly irregular spiking of cortical neurons has long been a puzzle for theories of neural coding and is often interpreted as a consequence of biological noise. However, cortical neurons can respond reliably to fluctuating inputs (58). In our model, irregular spiking can reflect both the temporal structure of the input and the task demands of action selection through bursts. We found that perturbing spike timing while maintaining firing rates, or penalizing bursts during learning, reduced both super-Poisson spiking and task performance (data not shown). Our results are consistent with previous studies in which irregular spiking emerges under homeostatic plasticity (7, 59) and further suggest that irregular spiking is an emergent property of neural computation under loose homeostatic regulation.

We found that interspike interval (ISI) distributions in the best-performing networks resembled those reported across mammalian forebrain regions (3). Spiking activity in these networks was characterized by two modes, with relatively regular, high-rate activated-state (AS) periods and a low-rate ground-state (GS) mode of isolated, irregular spikes (Fig. 4F). While GS spikes may be too sparse to carry rate-coded signals over short downstream integration windows, our model suggests that they may play an important role in maintaining neuronal eligibility for learning. During the GS, neurons remained sensitive to inputs, with membrane potentials fluctuating near threshold despite emitting few spikes. Experimental studies of three-factor learning rules suggest that both postsynaptic spiking and subthreshold depolarization can contribute to the formation of synaptic eligibility traces, which allow subsequent neuromodulatory signals to drive synaptic plasticity (60). Thus, the low-rate ground state may provide a regime in which neurons remain eligible for plasticity without continuously emitting spikes to drive downstream neurons. High-rate AS periods, in turn, may carry task-relevant information through brief high-frequency events (61). The two spiking modes may therefore play complementary roles in learning and computation: maintaining their capacity for learning during low-rate periods while carrying out task-dependent computation during high-rate periods.

Finally, we asked how firing-rate homeostasis could be implemented in biological circuits. Several homeostatic mechanisms regulate neuronal firing, including synaptic scaling (9), inhibitory spike-timing-dependent plasticity (iSTDP) (7), and intrinsic plasticity (IP) (38). When we replaced gradient-based homeostasis with these rules in networks obeying Dale’s law, iSTDP alone provided most of the performance benefit, followed by IP, while networks with synaptic scaling performed worst (Fig. 6D,F). Interestingly, while inhibitory plasticity has previously been shown to produce E/I balance in models of cortical networks (7, 39), we found that networks with inhibitory plasticity learned effectively without reaching tight balance (Fig. 6G). A loose E/I balance may be sufficient to maintain low-rate irregular spiking while allowing larger fluctuations in synaptic input to drive task-dependent activity. Inhibitory plasticity may be particularly suited to supporting learning because it can compensate for changes in excitatory drive without directly modifying the excitatory synapses involved in learning. Previous theoretical work has suggested that experimentally observed homeostatic mechanisms are too slow to counteract the positive feedback associated with Hebbian plasticity, motivating the existence of rapid compensatory processes that operate alongside slower homeostatic mechanisms (49, 62). Task-trained rate networks obeying Dale’s law has also shown that task learning can disrupt dynamical E/I balance, and that appropriately regularizing synaptic weights can preserve this balance during learning (63). Together, these results suggest that fast and loose homeostatic regulation may maintain neuronal participation during learning while allowing task-dependent activity patterns to emerge. Slower homeostatic mechanisms may complement this process by restoring firing-rate distributions over longer timescales, with their expression depending on behavioral states such as sleep and wakefulness (23, 64, 65). Our model makes three experimental predictions. First, blocking inhibitory plasticity during learning should slow reward-based learning, make cortical spiking more regular, and increase the fractions of silent and high-rate neurons, with stronger effects than blocking synaptic scaling or intrinsic plasticity. Second, animals that achieve better task performance should exhibit more irregular spiking and a greater fraction of ground-state intervals in task-related brain regions. Third, blocking homeostatic plasticity during learning should impair reversal learning and the acquisition of new tasks more than initial task learning

More broadly, task-trained spiking networks provide a framework for linking biological mechanisms, spiking activity, and behavior. While task-trained rate networks have been used to relate neural activity to behavior (32, 34, 35), they lack realistic subthreshold and spiking dynamics, and spiking circuit models are often designed for specific tasks or cell types. Here, the same network of spiking neurons learned both control tasks from low-dimensional observations and gridworld navigation tasks from egocentric sensory input using a local learning rule, without predefined cell types or task-specific circuitry. The same approach could be used to study how other neuro-physiological constraints, such as slow synaptic channels, short-term plasticity, and connectivity, shape spiking dynamics and behavior.

Taken together, our results suggest that homeostatic plasticity serves a function similar to regularization in machine learning, beyond limiting energy expenditure. Loose target-rate homeostasis maintains a learning regime characterized by irregular spiking at low rates. This may explain the functional role of the spiking properties observed in the mammalian forebrain, and links firing-rate homeostasis, irregular spiking, and spike-based learning.

## Materials and Methods

### Neuron and synaptic models

We built a recurrent network of adaptive leaky integrate-and-fire neurons with current-based synapses (29, 31), with a 1ms simulation time step. Each neuron *j* filters its recurrent and external input spikes into a synaptic current, which its membrane potential then integrates. Here 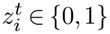 is the spike of recurrent neuron *i* and 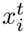 is the spike input from encoder channel *i*,

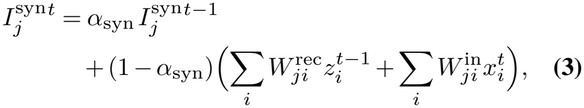

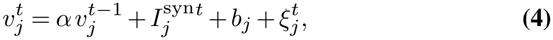

with membrane and synaptic decays 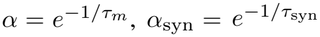, bias *b*_*j*_, and Gaussian white noise 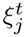 that gives *v* a stationary SD of *σ*_noise_. A neuron spikes when its membrane potential crosses an adaptive threshold 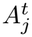 and is then soft-reset,

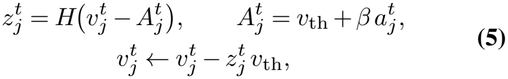

where *H* is the Heaviside function. After a spike, the neuron is refractory for *t*_ref_ steps, during which its membrane potential is held at zero and it cannot spike. The adaptation variable accumulates the neuron’s own spikes and decays with 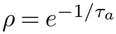,

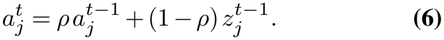

Input weights were initialised from *N*(0, 1*/N*_in_), with *N*_in_ input channels. Recurrent weights were drawn from *N*(0, 1*/N*) without self-connections and rescaled to a spectral radius of 0.9, and biases started at zero.

### Tasks

We trained networks on five reinforcement-learning tasks with discrete actions, plus a continual-learning variant of the MiniGrid tasks (Table 1). In CartPole, the agent balances a pole on a moving cart. It observes the cart position and velocity and the pole angle and angular velocity, 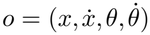, and pushes the cart left or right. Each step earns *r* = +1 until the pole falls or the cart leaves the track. Acrobot is a two-link pendulum whose free end must be swung above a target height. The observation 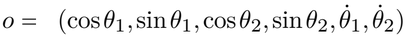 contains both joint angles and their angular velocities, and the agent applies a torque of −1, 0 or +1 to the joint. Every step costs *r* = −1 until success. In Pong, the agent controls a paddle against the built-in opponent. It observes the ball position and both paddle positions, moves the paddle up or down or keeps it still, and scores *r* = ±1 per point. The serve angle was randomised. The two MiniGrid tasks are navigation in a 9 × 9 grid, either an open room (Empty) or four connected rooms (FourRooms) (66). The agent observes an egocentric 5 × 5 RGB view (3 × 5 × 5 input) and turns left, turns right or moves forward. Reaching the goal gives *r* = +1 and moves the goal to a random location, and every other step costs *r* = −0.01. In the continual task (FloorContext, Fig. 5F), an open 9 × 9 room holds a red and a blue target. Each of eight contexts sets a visible floor color and which target gives *r* = +1, while the other gives *r* = −1. Touching either target respawns both, and the rewarded color alternates across the context list. Contexts switched every 2500 episodes, in a random order for each seed.

Training was online, one episode at a time, for 2500 episodes (5000 for FourRooms). Each episode started from a different random seed and was capped at the step limit in Table 1. Weights were updated online every 100 environment steps.

### Input and encoder

Observations were converted into spikes by a self-supervised spiking encoder, which was trained before reinforcement learning and then frozen.

The encoder first produced a bounded input vector *y*^*t*^. In the vector tasks (CartPole, Acrobot, Pong), *y*^*t*^ was the observation, each variable normalised to [−1, 1] with a running min-max estimate. In the MiniGrid tasks (Empty, FourRooms), the 3 ×5 ×5 egocentric image passed through two 3 × 3 convolutional layers (16 and 32 filters, stride 1, zero padding), each followed by a spiking nonlinearity *H*(· −*θ*_enc_), and a linear layer mapped the second layer’s spikes *s*^*t*^ onto a latent *y*^*t*^ = tanh(*W* ^*h*^*s*^*t*^ + *b*^*h*^) ∈ [−1, 1]^*L*^ with *L* = 16. Each variable *y*_*d*_ was then expanded into *M* Gaussian tuning curves with centres *µ*_*m*_ evenly spaced on [−1.1, 1.1] and width *σ*_*c*_, which drove a layer of *N*_enc_ spiking units,

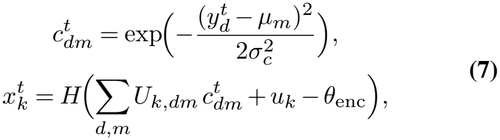

where *U* and *u* are the encoder weights and biases and *θ*_enc_ is the firing threshold. The spikes *x*^*t*^ were the network input. The encoder units have no memory across environment steps, so their spikes depend only on the current observation. A linear decoder *D* reconstructed *y*^*t*^ from the spikes, *ŷ*^*t*^ = *Dx*^*t*^, and in MiniGrid a transposed-convolution decoder also reconstructed the image from *y*^*t*^.

### Pre-training

Each encoder was trained for 5000 episodes under a random policy with Adam (learning rate 10^−3^, gradient norm clipped at 1; Table 3), using the triangular surrogate gradient of the recurrent network (*γ*_surr_ = 0.3, width *θ*_enc_) for every spiking unit. The loss was the mean squared reconstruction error, of the observation for vector tasks and of the image and the latent for MiniGrid, each divided by a running average of its own root mean square so that the terms had comparable scales. Two regularisers were added. A penalty 0.1 ⟨max(0, |*a*| −atanh 0.9)^2^⟩ on the pre-tanh activation *a* kept the latent out of saturation, and a firing-rate term (*c* = 0.1) pulled each encoder unit towards spiking on 1.5% of environment steps. The trained encoder was frozen during reinforcement learning, and its output *x*^*t*^ was held fixed over the *K* simulation steps (micro-steps) of each environment step.

**Table 3.** Encoder architecture and pre-training hyperparameters.

| Symbol | Description | Value |
|---|---|---|
| *Architecture* |  |  |
| *M* | tuning curves per variable | 20 |
| *σ<sub>c</sub>* | tuning-curve width | 0.116 |
|  | tuning-curve centres | [−1.1, 1.1] |
| *N*<sub>enc</sub> | spiking encoder units | 200 |
| *θ*<sub>enc</sub> | spiking threshold | 0.1 |
|  | CNN filters (MiniGrid) | 16, 32 |
|  | CNN kernel, stride (MiniGrid) | 3 × 3, 1 |
| *L* | latent dimension (MiniGrid) | 16 |
| *Pre-training* |  |  |
|  | episodes (random policy) | 5000 |
|  | optimiser | Adam |
|  | learning rate | 10<sup>−3</sup> |
|  | gradient-norm clip | 1 |
| *γ*<sub>surr</sub> | surrogate-gradient amplitude | 0.3 |
|  | reconstruction weights (image, latent) | 1, 1 |
|  | error normalisation (EMA decay) | 0.95 |
|  | latent saturation penalty | 0.1 |
|  | firing-rate penalty | 0.1 |
|  | target spike probability per env. step | 0.015 |
|  | firing-rate EMA time constant | 200 env. steps |

### Plasticity rule

We trained the recurrent weights *W* ^rec^, input weights *W* ^in^ and biases *b* online with adaptive e-prop, an eligibility-trace approximation to backpropagation through time (29), using *O*(*N*) form of the eligibility trace (31). The traces were updated at every simulation step.

Each eligibility trace factorises into a presynaptic term *ϵ*_*x,i*_ and a postsynaptic term. The presynaptic term passes the presynaptic spikes through the synaptic filter and then through a second filter with decay 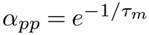,

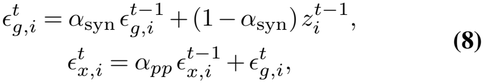

with 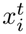 in place of 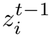 for input synapses. The postsynaptic term has a voltage component *ϵ*_*v,j*_ and an adaptation component *ϵ*_*a,j*_,

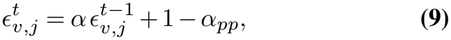

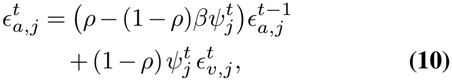

where 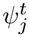 is a triangular surrogate gradient centred on the adaptive threshold, which replaces the derivative of the non-differentiable spike,

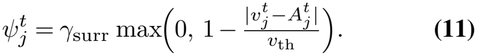

During the refractory period, 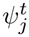 and 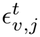 are set to zero. The postsynaptic term is low-pass filtered with the readout decay 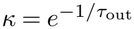 and multiplies the presynaptic term to give the eligibility trace,

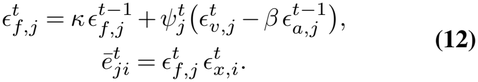

The bias *b*_*j*_ has no presynaptic factor, so its eligibility trace is 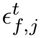.

The learning signals were applied once per environment step, at its last micro-step, so from here on *t* counts environment steps. Each weight change sums a per-neuron task learning signal 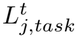 and a homeostatic learning signal 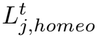, both gated by the eligibility trace of the synapse (Fig. 1A,B),

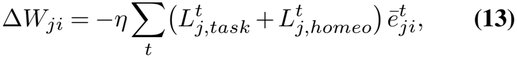

and the bias change uses the postsynaptic trace in place of 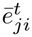,

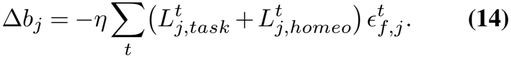

Both sums were accumulated over each update window and applied with AdamW. The forms of 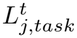 *and* 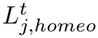 are given below.

### Task learning

The network was trained as an actor-critic, with a policy readout *π* and a value readout *V*. At each environment step, it ran *K* micro-steps on the same held input. Both readouts integrate the spikes through a filtered trace 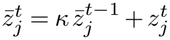 and were evaluated at the last micro-step,

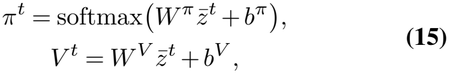

and the action *a*^*t*^ was sampled from *π*^*t*^. The temporal-difference error compares the bootstrapped one-step return with the current value estimate in symlog space (67),

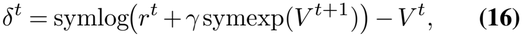

where symlog(*x*) = sign(*x*) ln(1 + |*x*|) and its inverse symexp compress reward magnitudes across tasks, and *V* ^*t*+1^ = 0 at termination. Before entering any update, *δ*^*t*^ was divided by a running average of |*δ*^*t*^| (decay 0.95, floored at 0.1). Because the temporal-difference gradients of all weights and biases are proportional to *δ*^*t*^, this normalisation gives them a similar scale in every task, whatever its reward structure (67).

The error reached the recurrent neurons through the learning signal

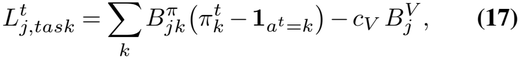

where *B*^*π*^, *B*^*V*^ are feedback weights. They were initialised at random, independently of the readout weights, with entries drawn from *N*(0, 1*/N*), and were then trained to align with *W*^*π*T^, *W*^*V* T^ (29). Because reward arrives after the activity that earned it, the task term of Eq. (13) is credited to past eligibility through a discounted trace and gated by the temporal-difference error,

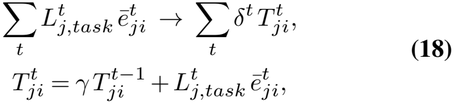

and likewise for the biases with 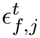 in place of 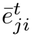. The factor 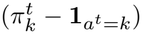 is the gradient of the negative log-probability of the taken action with respect to the logits. Weighting it by *δ*^*t*^ in Eq. (18) therefore makes the update an advantage actor-critic ascent on the expected return E[∑_*t*_ *γ*^*t*^*r*^*t*^].

The readout weights were trained with the same error, through discounted traces of their own gradients,

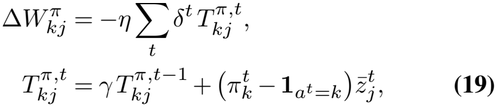

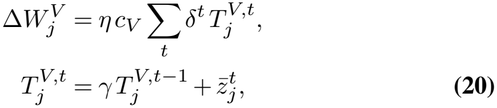

and likewise for the biases *b*^*π*^, *b*^*V*^. The feedback weights *B*^*π*^, *B*^*V*^ received the same updates and weight decay as *W*^*π*T^, *W*^*V* T^, so they converge to the readout weights. An entropy bonus kept the policy stochastic. It adds −*c*_*H*_ *H*(*π*^*t*^) to the loss, with *H*(*π*) = −∑_*k*_ *π*_*k*_ ln *π*_*k*_, whose gradient with respect to the logits is

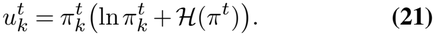

Because the bonus is not bootstrapped, it was applied at once, without the discounted trace or the temporal-difference error. The policy readout received 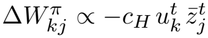, and the recurrent and input weights received the learning signal 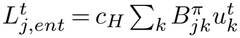 through the same eligibility traces as in Eq. (13). All gradients were accumulated over 100 environment steps, clipped to three times the running average of their global norm, and applied with AdamW.

### Firing rate homeostasis rule

In the firing-rate homeostasis rule, each neuron tracked an exponential moving average of its own spikes,

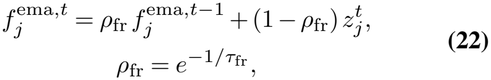

updated at every simulation step and initialised at the target rate *f*_target_ (0.010 spikes per step, i.e. 10 Hz). Its deviation from the target was applied as a second learning signal, read out once per environment step and passed through the same eligibility traces as the task (Eq. (13) and Eq. (14)),

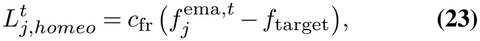

where the gain *c*_fr_ sets the strength of firing-rate regularisation. The rule lowers the rate of neurons whose recent activity exceeds the target and raises it otherwise. Since *δ*^*t*^ is normalised, *c*_fr_ fixes the relative weight of the two signals independently of the task. At initialisation and *c*_fr_ = 1, the per-neuron root mean square of the task signal (≈0.055 for *N* = 500) is about nine times that of the homeostatic signal at the target rate (≈0.006), so the task accounts for ~90% of the total. Unlike previous regularisation methods based on trial- or population-averaged firing rates (24, 29), our rule regulates each neuron’s recent activity, consistent with biological homeostasis (6), thereby constraining both the mean rate and its within-trial fluctuations.

### Pre-homeostasis

Where indicated, networks first received *N*_pre_ additional updates with homeostasis alone (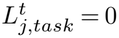, no task and no reward). The input was Poisson, 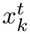 ~ Bernoulli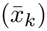, where 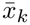 is the mean rate of encoder unit *k* measured over 2000 environment steps of a random policy on a separate copy of the environment. Task training then continued either with *c*_fr_ unchanged (pre-homeostasis + task homeostasis) or with *c*_fr_ = 0 (pre-homeostasis only). Networks trained with task homeostasis from the start form the no-pre-homeostasis group.

### Dale’s law and biological homeostatic plasticity

In Dale networks, a fraction *f*_*E*_ of neurons were excitatory (E) and the rest inhibitory (I), and each presynaptic neuron had a fixed sign,

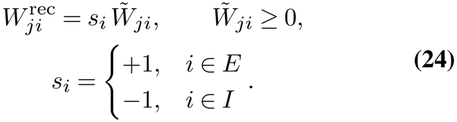

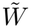was drawn from a gamma distribution (shape 2), with inhibitory columns scaled by *f*_*E*_*/*(1 −*f*_*E*_) to balance excitation and inhibition onto each neuron (34), and then rescaled to a spectral radius of 0.9 on the signed matrix. Input weights were non-negative, drawn from *U*(0, 1/*N*_in_). Gradients were mapped onto 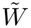 by the chain rule 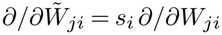. After each update, negative entries of 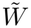 and *W* ^in^ were clipped to zero and the first Adam moment was reset at the boundary. The policy and value were read out from E neurons only.

To compare with biological mechanisms, the e-prop homeostatic term was replaced by local plasticity rules. Like the e-prop gradients, the local updates were collected over each 100-step update window and applied through the same AdamW step. Their combined update was scaled to the same size as the e-prop homeostatic update, so every homeostatic rule learned at the same rate, set by *c*_fr_, and is directly comparable with gradient-based homeostasis.

Inhibitory spike-timing-dependent plasticity (iSTDP) (7) acts on inhibitory synapses through presynaptic and postsynaptic spike traces 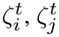 with a time constant of 20 ms,

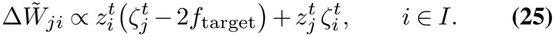

Synaptic scaling (9) multiplicatively rescales excitatory recurrent and input weights,

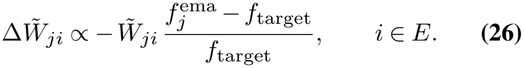

Intrinsic plasticity (38) adapts only excitability through bias, 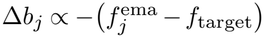.

### Analysis

Each trained network was analysed on 30 episodes of its final checkpoint, with frozen weights, actions sampled from the policy, the same 30 episode seeds for every network, and at most 4000 environment steps.

### Performance

The performance of a network was the area under its learning curve (AUC), the mean over training of the 100-episode running average of the return. AUC was min-max normalised within each task, so that 0 and 1 are the worst and best network of that task’s homeostasis plane (*f*_target_ × *c*_fr_, 2000 networks). Every other group of the same task was placed on this scale.

### Firing rate

The rate of neuron *j* was its spike count divided by the duration of the rollout, and the network rate was its mean over neurons. A neuron was active if its rate was at least 1 Hz, and the active fraction is the percentage of active neurons.

### Spike irregularity

From each neuron’s inter-spike intervals (ISIs), we computed the coefficient of variation and its local version over consecutive pairs (37),

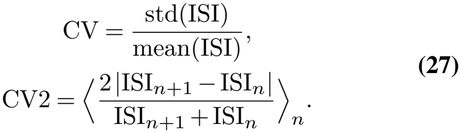

Both equal 1 for a Poisson process, and CV2 ignores slow rate fluctuations. Each was computed per episode, averaged across episodes (exponential moving average, weight 0.1) and reported as the median over neurons.

### ISI mixture model

Following (3), we fit each neuron’s ISI distribution with a mixture of two gamma distributions. ISIs were pooled over 30 episodes, and only neurons with at least 30 ISIs were fit. The model was fit on log ISIs, *t* = ln ISI, where a gamma-distributed ISI with shape *k* and scale *θ* has density

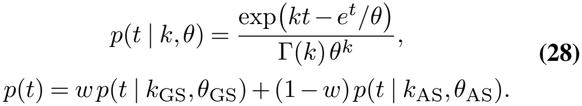

Parameters were estimated by maximum likelihood. The component with the longer mean ISI *kθ* was taken as the slow ground-state (GS) mode and the other as the fast active-state (AS) mode. Each mode has rate 1*/*(*kθ*) and 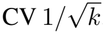, and *w* (the GS weight) is the fraction of intervals in the slow mode.

### E/I balance

In Dale networks, the synaptic current onto each E neuron was split into its excitatory part 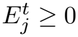 and inhibitory part 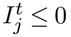. The balance of neuron *j* was

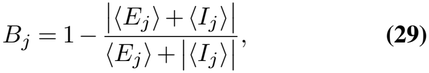

where ⟨ · ⟩ is the mean over time. *B*_*j*_ = 1 when excitation and inhibition cancel on average and *B*_*j*_ = 0 when one of them is absent. The network value is the median over E neurons.

### Correlation analysis

Across the homeostasis plane, we computed the Spearman correlation *ρ* between performance (AUC) and ISI CV, ISI CV2, and a joint score that is high only when both are high, the smaller of a network’s two percentile ranks. 95% confidence intervals used the Fisher *z* transform with standard error 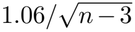.

## Author contributions

Huihong Li: Conceptualization, Methodology, Software, Formal Analysis, Writing – Original Draft, Visualization. Daniel Levenstein: Conceptualization, Supervision, Writing – Original Draft, Writing – Review & Editing, Funding Acquisition.

## Acknowledgments

We thank our lab members for engaging discussions and improvements of the manuscript. This work was supported by The Lawrence Family Fund and the McCance Fellowship.

